# Autoregulatory splicing of the SAFB homolog PHM-2 couples exon choice to organismal function in *C. elegans*

**DOI:** 10.64898/2026.12.22.776025

**Authors:** Sakia Ferdousy, Mashirah Siddiqui, Willie C. Barron, Yashas Ashili, Lishuang Zhu, Bojun Chen

## Abstract

Scaffold attachment factor B (SAFB) proteins are a family of evolutionarily conserved DNA- and RNA-binding proteins involved in diverse cellular processes. In the nematode *Caenorhabditis elegans*, mutations in *phm-2*, which encodes the sole SAFB ortholog in worms, cause pronounced morphological defects and an extended reproductive lifespan. However, the *in vivo* molecular functions of PHM-2 remain largely unclear. Here, through RNA-seq and functional analyses, we show that loss of *phm-2* causes extensive changes in gene expression and alters alternative splicing in a subset of genes. Importantly, we identify an autoregulatory alternative splicing mechanism in which PHM-2 promotes skipping of a large alternative exon in its own transcript. This autoregulatory alternative splicing does not affect *phm-2* transcript stability but instead modulates the production of functionally critical PHM-2 isoforms, likely through a negative feedback mechanism. Functional analyses further demonstrate that only the long isoform, PHM-2L, can rescue *phm-2* mutant phenotypes. Moreover, overexpression of PHM-2L in either the pharynx or neurons causes deleterious phenotypes, underscoring the requirement for proper isoform dosage and tissue-specific control. Together, our findings establish PHM-2 as an important regulator of gene expression and alternative splicing and reveal a previously unrecognized autoregulatory mechanism that connects alternative exon choice to protein function and organismal physiology.

**Author Summary:** PHM-2 is a protein in the roundworm *Caenorhabditis elegans* that belongs to a family of proteins that bind both DNA and RNA. Worms lacking functional PHM-2 have a scrawny body shape and can reproduce for longer than normal. Despite these striking phenotypes, how PHM-2 functions in living animals remains poorly understood. In this study, we found that loss of PHM-2 changes the expression levels of many genes and alters how cells process some of their RNA messages. Remarkably, PHM-2 also controls how its own RNA message is processed through a process called alternative splicing, in which cells choose which segments of an RNA message to keep. Specifically, PHM-2 controls whether a large segment is included in its own RNA message, resulting in longer or shorter forms of the protein. Only the longer form restored normal traits in mutant worms. In addition, producing too much of the longer form in the pharynx or nervous system causes harmful effects. Our findings suggest that PHM-2 regulates the production of its own protein forms and that maintaining the proper balance of these forms is important for normal animal physiology.

## Introduction

RNA-binding proteins (RBPs) are fundamental regulators of post-transcriptional gene expression and play essential roles at every stage of the RNA life cycle, from alternative splicing to post-transcriptional modification to RNA transport, stability, and translation [1–3]. These proteins often function in interconnected regulatory networks, in which multiple RBPs can act on the same RNA and individual RBPs can regulate many different RNAs [4, 5]. Changes in the abundance, cellular localization, or activity of RBPs may cause widespread effects on gene expression [6, 7]. Maintaining RBP levels and activity within an appropriate physiological range is thus critical for cellular homeostasis.

RBP levels and activities can be regulated at multiple points along the gene expression pathway [6, 8, 9]. One particularly important mechanism for maintaining RBP levels is autoregulation, in which an RBP binds to cis-regulatory elements within its own pre-mRNA or mRNA to control its expression [6]. A frequently observed form of autoregulation is alternative splicing coupled to nonsense-mediated mRNA decay (AS-NMD) [6]. When RBP levels are elevated, alternative splicing events may be induced to produce transcripts containing a premature stop codon, which are subsequently targeted for degradation by the NMD pathway [10–13]. Many splicing factors, including members of the SR and hnRNP protein families, use such negative feedback mechanisms to maintain relatively stable expression levels [14–17]. Beyond AS-NMD, autoregulation can also occur through alternative polyadenylation (e.g., changes in 3′ UTR usage) [18–20], alternative splicing that generates functionally distinct protein isoforms [21–23], nuclear retention [15, 18], changes in mRNA stability [15, 24], and translational repression [15, 25].

In this study, we revealed an autoregulatory mechanism for PHM-2, a DNA- and RNA-binding protein that belongs to the evolutionarily conserved scaffold attachment factor B (SAFB) family [26], in the nematode *C. elegans*. In mammals, SAFB proteins are widely expressed and participate in diverse cellular processes, including transcription and RNA processing [27–34], DNA damage repair and genome maintenance [35, 36], apoptosis [37, 38], and cellular stress responses [39–41]. Consistent with their roles in RNA processing, SAFB1 has been shown to regulate the splicing of genes involved in synaptic and axonal functions [42]. A recent study using human, mouse, and *Drosophila* cell models demonstrated an evolutionarily conserved role for SAFB proteins in RNA-mediated suppression of transposable elements [43]. More recently, an additional role for SAFB proteins has been identified in microRNA biogenesis, in which SAFB1/2 facilitate the processing of suboptimal miRNA hairpins during miRNA cluster assistance [44].

Here, we investigated the molecular functions of PHM-2 in *C. elegans* through transcriptomic profiling and functional analysis. We found that loss of PHM-2 alters the expression of numerous genes associated with protein dephosphorylation, defense responses, cuticle organization, and metabolic processes. Importantly, we found that PHM-2 regulates the alternative splicing of its own transcript and that this autoregulatory mechanism contributes to PHM-2 function *in vivo*. Our findings suggest that autoregulatory alternative splicing of PHM-2 links RBP homeostasis to organismal physiology in *C. elegans*.

## Results

### Loss of PHM-2 leads to extensive changes in gene expression

To investigate the molecular functions of PHM-2 in regulating gene expression, we performed RNA sequencing (RNA-seq) on *phm-2* mutant and *wild type* animals collected at mixed developmental stages. The *phm-2* mutant allele *zw93* used for RNA-seq carries a premature stop codon in a shared exon [45], which is predicted to disrupt all PHM-2 isoforms. Differential gene expression analysis identified 2,806 significantly upregulated genes and 225 significantly downregulated genes in *phm-2* mutants compared with *wild type* animals (|log2fold change| > 1, adjusted *p*-value < 0.05; **Figure 1A** and **Supplemental Table 1**).

**Figure 1.**
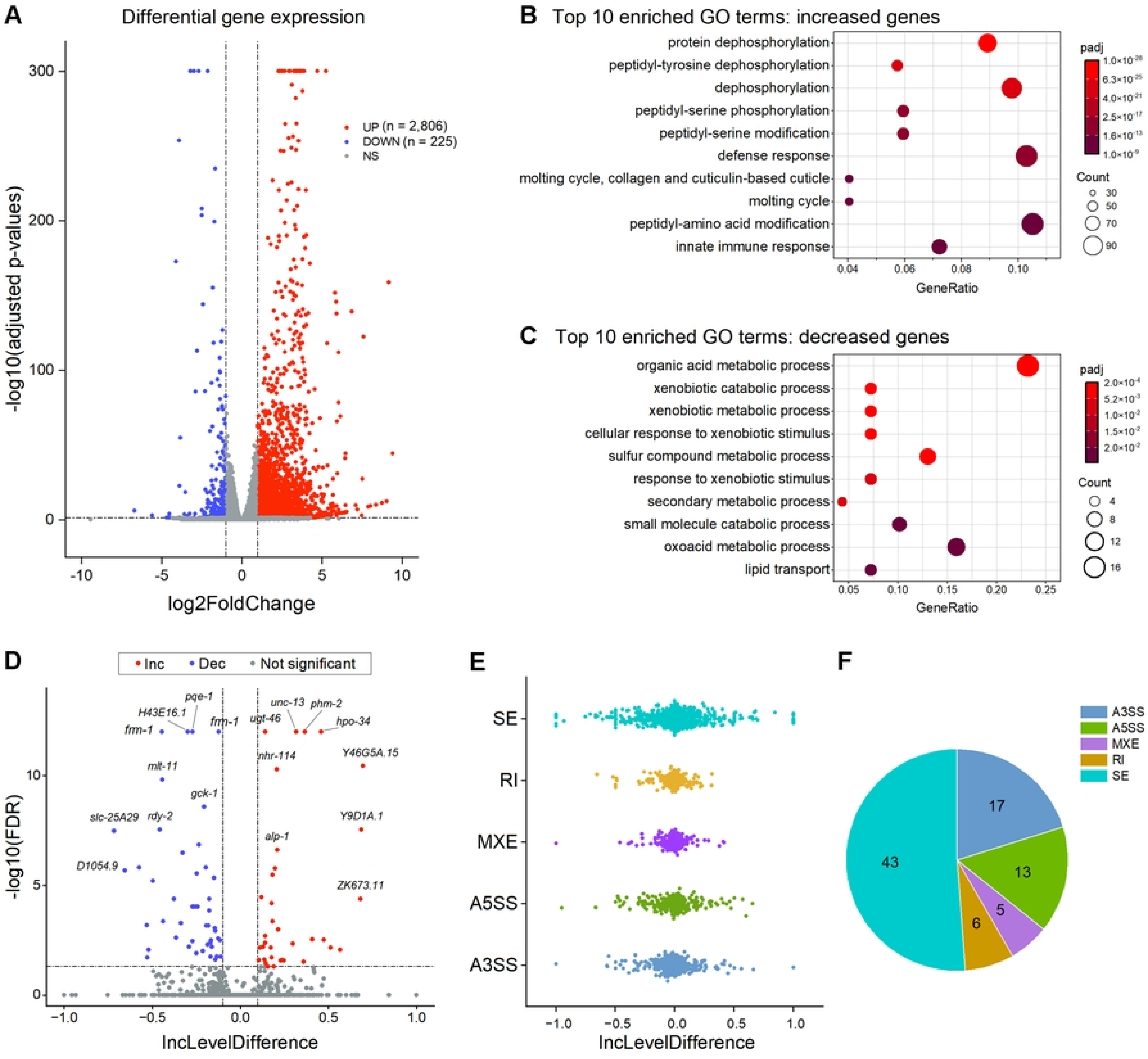
Differential gene expression and alternative splicing changes in *phm-2* mutants. (**A**) Volcano plot showing differentially expressed genes in *phm-2(zw93)* mutants compared with *wild type*. Significantly upregulated genes (n=2,806) are shown in red, and significantly downregulated genes (n=225) are shown in blue, with the threshold set at |log2(fold change)| > 1 and adjusted *p*-value < 0.05. (**B**) Dot plots showing top 10 enriched Gene Ontology (GO) Biological Process terms among upregulated genes in *phm-2* mutants. Upregulated genes are predominantly enriched for protein dephosphorylation and defense-response processes. (**C**) Dot plots showing top 10 enriched GO Biological Process terms among downregulated genes in *phm-2* mutants. Down-regulated genes are enriched for metabolic- and xenobiotic-related processes. In (**B**) and (**C**), the dot size represents the number of genes associated with each GO term, and the color indicates the adjusted *p*-value. (**D**) Volcano plot of alternative splicing (AS) events in *phm-2* mutants compared with *wild type*. Each dot represents one alternative splicing event. The x-axis indicates the difference in exon inclusion levels (IncLevelDifference), and the y-axis indicates statistical significance expressed as −log10(FDR). Red and blue dots represent significantly increased (IncLevelDifference > 0.1) and decreased (IncLevelDifference < −0.1) exon inclusion, respectively, while gray dots indicate events that did not reach statistical significance. A total of 35 events showed increased exon inclusion and 49 showed decreased exon inclusion (FDR < 0.05). Names of some genes with significant AS changes are indicated. (**E**) Distribution of exon inclusion-level differences for five classes of alternative splicing event: skipped exon (SE), retained intron (RI), mutually exclusive exons (MXE), alternative 3′ splice site (A3SS), and alternative 5′ splice site (A5SS). Each point represents an individual AS event. (**F**) Distribution of the 84 significantly altered AS events among the five major splicing categories.

Gene Ontology (GO) enrichment analysis revealed that upregulated genes were enriched for terms related to protein dephosphorylation, innate immune and defense responses, and cuticle-related processes including the molting cycle and collagen- and cuticulin-based cuticle organization (**Figure 1B**). These changes may be related to the morphological and immunological phenotypes observed in *phm-2* mutants [46]. In contrast, downregulated genes were enriched for metabolic and catabolic processes such as organic acid metabolic process, xenobiotic metabolic process, sulfur compound metabolic process and small molecule catabolic process (**Figure 1C**).

We also performed KEGG pathway analysis on the differential expressed genes. No pathways were significantly enriched among the upregulated genes at an adjusted *p*-value < 0.05 (**Supplemental Figure 1A** and **Supplemental Table 1**). Among the downregulated genes, however, 13 pathways were significantly enriched, including beta-alanine metabolism, alpha-linolenic acid metabolism, propanoate metabolism, tryptophan metabolism and the peroxisome (**Supplemental Figure 1B** and **Supplemental Table 1**). Together, these results indicate that loss of PHM-2 broadly alters gene expression, with protein dephosphorylation representing the most strongly enriched GO term among upregulated genes, alongside terms related to defense responses and cuticle organization. Downregulated genes, by contrast, were predominantly associated with metabolic and catabolic processes.

### Loss of PHM-2 alters a limited number of alternative splicing events

Since mammalian SAFB proteins have been implicated in RNA processing [27, 42, 47], we next investigated whether loss of PHM-2 affects alternative splicing. Using rMATS, we identified 84 significant alternative splicing (AS) events (FDR < 0.05) affecting 72 genes in *phm-2* mutants compared with *wild type* animals (**Figure 1D** and **Supplemental Table 2**). Among these events, 49 showed decreased exon inclusion and 35 showed increased exon inclusion in the mutants. The magnitude of the inclusion-level differences (IncLevelDifference) varied across AS event types (**Figure 1E**). The significant events comprised 43 skipped exon (SE) events, 17 alternative 3′ splice site (A3SS) events, 13 alternative 5′ splice site (A5SS) events, 6 retained intron (RI) events, and 5 mutually exclusive exon (MXE) events (**Figure 1F**). SE events account for approximately 51% of the total, suggesting that exon skipping is the predominant type of AS alteration associated with PHM-2 loss.

Several genes exhibiting differential splicing may be relevant to the morphological, immune, and reproductive phenotypes of *phm-2* mutants (**Supplemental Table 2**). These include genes associated with cuticle organization, extracellular matrix structure, and cell-matrix attachment (*mlt-11*, *rdy-2*, *noah-1*, and *let-805*), as well as genes implicated in neuroprotection (*pqe-1*) [48], germ cell apoptosis (*gck-1*) [49], growth and metabolism (*daf-15*) [50], and TGF-β signaling (*daf-3*) [51]. Interestingly, we also identified a significant skipped exon (SE) event in *phm-2* itself (ΔPSI = +0.367, FDR = 0; **Figure 1D** and **Supplemental Table 2**), indicating increased inclusion of the alternative exon in *phm-2* mutants relative to *wild type* animals.

### phm-2 autoregulates its own splicing by promoting skipping of a large alternative exon

The observation that alternative splicing of *phm-2* is significantly altered in *phm-2(zw93)* mutants raised the possibility that PHM-2 regulates its own pre-mRNA splicing. The *phm-2* gene has five predicted splice variants encoding three protein isoforms (**Figure 2A**). Two of these isoforms, consisting of 1,073 and 1,002 amino acids, respectively, are encoded by transcripts that include a large alternative exon, whereas the third isoform, consisting of 663 amino acids, is encoded by a transcript that lacks this exon. Analysis of RNA-seq data (sashimi plots, **Figure 2B**) showed that the large exon was included in approximately 63% of *phm-2* transcripts in *wild type* animals but in virtually all transcripts in each of the three biological replicates of the *phm-2* mutants.

**Figure 2.**
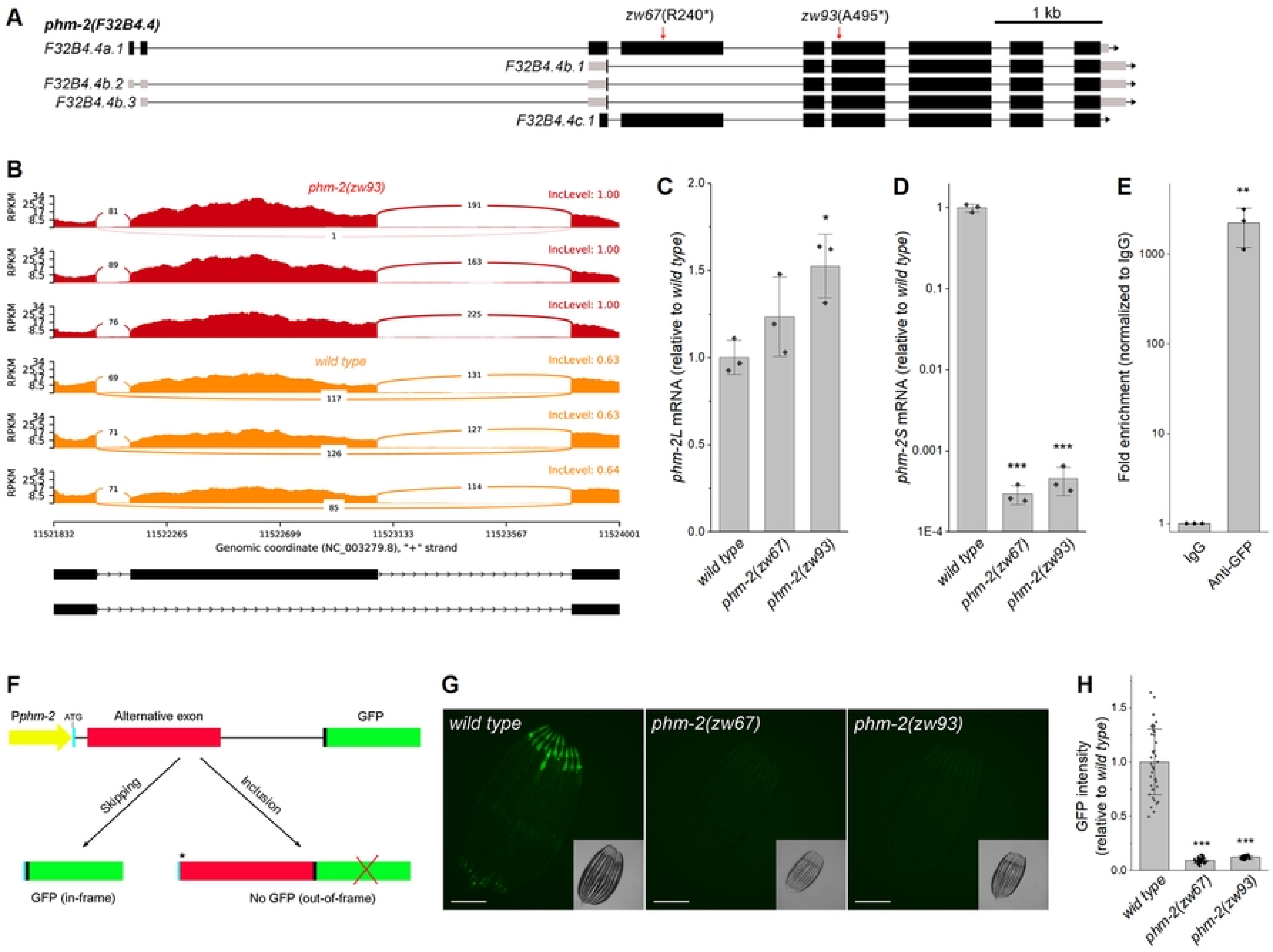
PHM-2 promotes skipping of its own large alternative exon. (**A**) Schematic representation of the *phm-2* gene structure and its predicted splicing variants. The positions of the premature termination mutations in *phm-2(zw67)* and *phm-2(zw93)* are indicated by red arrows. Black boxes and lines represent exons and introns, respectively, and gray boxes represent untranslated regions. (**B**) Sashimi plots showing alternative splicing of the large exon in three biological replicates of *phm-2(zw93)* and *wild type* animals. Junction reads are visualized as arcs connecting the pair of exons. Exon inclusion levels (IncLevel) are indicated for each sample. Vertical axis indicates modified RPKM values. Gene models are shown below the coverage plot, with exons represented by black boxes and the direction of transcription indicated by arrows. (**C**, **D**) RT-qPCR analysis of the long (**C**) and short (**D**) *phm-2* transcripts in *wild type*, *phm-2(zw67)*, and *phm-2(zw93)* animals using isoform-specific primers. Transcript levels are normalized to those from *wild type* animals. (n = 3 per group, * *p* < 0.05, *** *p* < 0.001 compared with *wild type*, one-way *ANOVA* followed by Tukey’s post hoc tests using ΔCt values). (**E**) RNA immunoprecipitation (RIP) followed by RT-qPCR analysis of *phm-2* mRNA associated with PHM-2::GFP. Immunoprecipitation was performed using an anti-GFP antibody or mouse IgG as a negative control. Enrichment is expressed relative to the IgG control. (n = 3 per group, \*\**p* < 0.01, paired sample *t*-test using ΔCt values). (**F**) Schematic representation of the splicing-dependent GFP reporter. GFP is fused in-frame with the short PHM-2 isoform and is expressed only when the large alternative exon is skipped. Inclusion of the large exon disrupts the GFP reading frame. (**G**) Representative fluorescence images of the splicing-dependent GFP reporter in *wild type*, *phm-2(zw67)*, and *phm-2(zw93)* animals. Corresponding differential interference contrast (DIC) images are shown in the insets. Scale bars = 250 µm. (**H**) Quantification of GFP fluorescence intensity in the reporter strains (n = 39 for *wild type*, 32 for *phm-2(zw67)*, and 37 for *phm-2(zw93)*). (*** *p* < 0.001 compared with *wild type*; one-way *ANOVA* followed by Tukey’s post hoc test). All bar graphs represent mean ± SD. Note that the y-axes in (**D**) and (**E**) are shown on a log_10_ scale.

To validate this splicing alteration, we performed RT-qPCR using isoform-specific primers to quantify the long and short *phm-2* transcripts in *wild type* animals and two *phm-2* mutant alleles. The *zw67* allele contains a premature stop codon within the large alternative exon (**Figure 2A**), which is predicted to disrupt the long isoforms. The abundance of the long transcripts was comparable between *wild type* and mutant animals, although a modest increase was observed in *phm-2(zw93)* mutants (**Figure 2C**). In contrast, consistent with the RNA-seq results, the short transcript was nearly undetectable in both *phm-2* mutant alleles (**Figure 2D**). These findings indicate that PHM-2 promotes skipping of its own large alternative exon.

Because *phm-2* mutations cause widespread changes in gene expression, the increased inclusion of the large exon could result indirectly from altered expression or activity of other splicing regulators. Alternatively, PHM-2 might regulate its own splicing through association with its pre-mRNA. To investigate this possibility, we generated an integrated strain expressing a PHM-2::GFP fusion under the control of the native *phm-2* promoter and performed RNA immunoprecipitation (RIP) using an anti-GFP antibody followed by RT-qPCR. *phm-2* RNA was enriched more than 1,000-fold in anti-GFP immunoprecipitates compared with the IgG controls (**Figure 2E**). These results suggest an association between PHM-2 and its own transcript and support a potential role for this interaction in autoregulatory splicing.

To determine whether skipping of the large alternative exon results in production of the short PHM-2 isoform, we generated a splicing-dependent GFP reporter in which GFP was fused in-frame downstream of the short isoform-specific coding sequence, such that GFP expression occurs only when the large alternative exon is skipped (**Figure 2F**). In *wild type* animals, the reporter produced strong GFP fluorescence, whereas GFP expression was nearly undetectable in both *phm-2* mutant alleles (**Figure 2G, H**). These results provide further evidence that PHM-2 promotes skipping of its own large alternative exon and that loss of PHM-2 markedly reduces production of the short isoform.

Since PHM-2 is a dual RNA/DNA-binding protein and mammalian SAFB proteins have been implicated in transcriptional regulation through interactions with chromatin [28, 52], we also investigated whether PHM-2 regulates its own transcription. We generated a *phm-2* promoter-driven GFP transcriptional reporter (P*phm-2::GFP*) and compared its expression between *wild type* and *phm-2* mutant animals. GFP expression was comparable between the two genotypes (**Supplemental Figure 2**), suggesting that loss of PHM-2 does not substantially affect *phm-2* promoter activity. Together, these results support a negative autoregulatory splicing mechanism in which PHM-2 associates with its own transcript and promotes skipping of the large alternative exon.

### The long but not the short PHM-2 isoform rescues phm-2 mutant phenotypes

*phm-2* mutant worms exhibit a scrawny body shape and a significantly extended reproductive lifespan, which was thought to result from a defective pharynx that leads to the accumulation of live bacteria in the intestine and subsequent activation of innate immune pathways [46]. Our observation that PHM-2 regulates the production of its own protein isoforms through alternative splicing suggests that the different isoforms may have distinct functional roles in producing these phenotypes. To test this possibility, we cloned the cDNAs encoding the longest and shortest PHM-2 isoforms and expressed them individually under the control of the *phm-2* promoter in the *phm-2(gk5114)* mutant. This mutant contains a deletion that removes the majority of the coding sequence, including the large alternative exon [53], and is predicted to be a null allele. We first examined reproductive performance by measuring daily progeny production, total brood size, and reproductive lifespan. As expected, *phm-2(gk5114)* mutants exhibited reduced brood size and prolonged reproductive lifespan compared with *wild type* animals (**Figure 3A**–**C**). Expression of the long PHM-2 isoform largely restored both total brood size and reproductive lifespan to *wild-type* levels. In contrast, expression of the short isoform failed to rescue these reproductive phenotypes (**Figure 3A**–**C**). These results suggest that the long PHM-2 isoform contributes to normal reproductive function.

**Figure 3.**
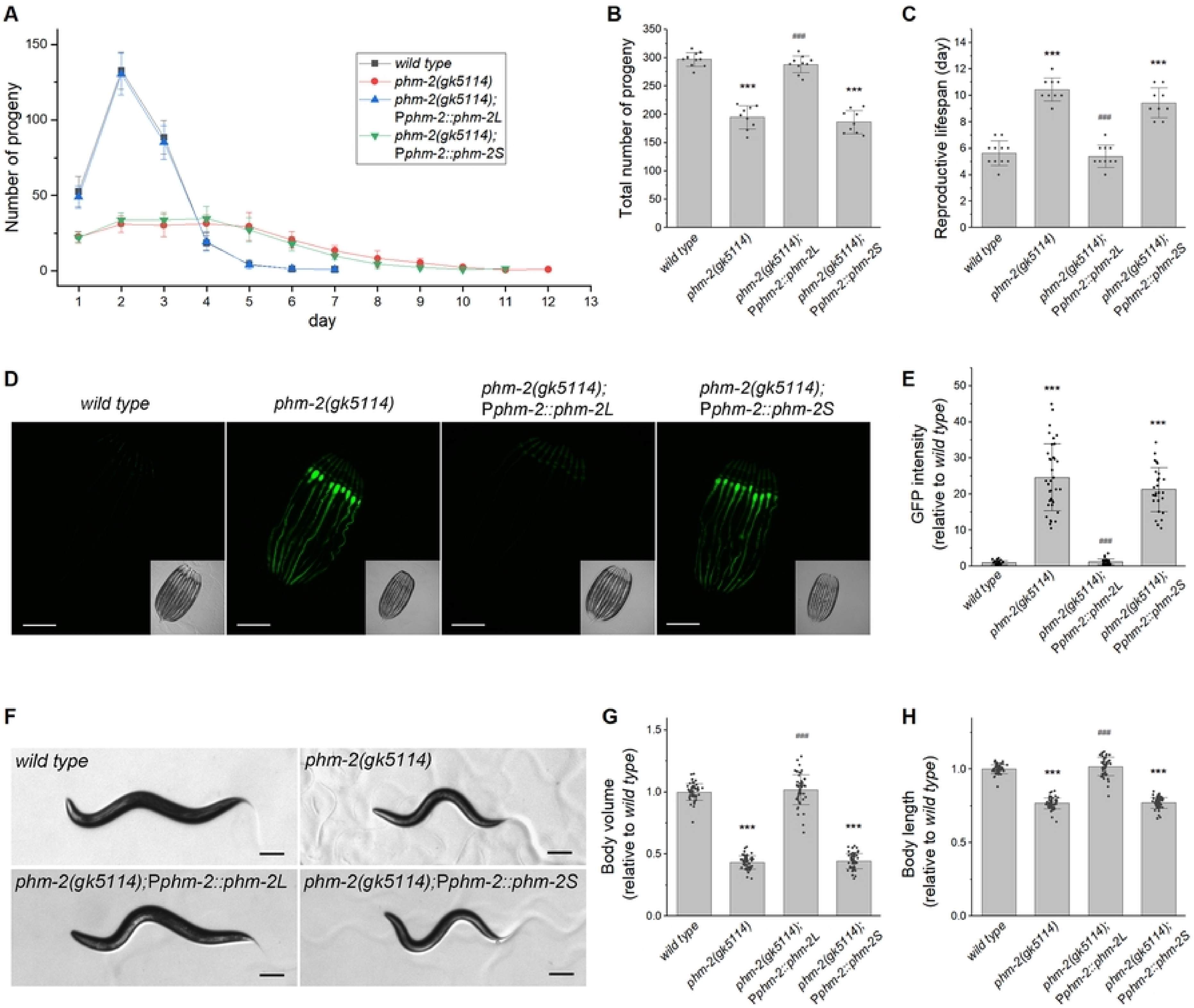
The long, but not the short, PHM-2 isoform rescues *phm-2* mutant phenotypes. (**A**) Daily progeny production of *wild type* (n = 11), *phm-2(gk5114)* (n = 9), and *phm-2(gk5114)* animals expressing either the long (*phm-2L*) (n = 10) or short (*phm-2S*) (n = 9) isoform under the control of the *phm-2* promoter (P*phm-2*). (**B**, **C**) Comparison of total brood size (**B**) and reproductive lifespan (**C**) of animals shown in (**A**). (**D**) Representative fluorescence images showing intestinal accumulation of GFP-expressing *E. coli* (OP50-GFP) in worms of the indicated genotypes. Corresponding DIC images are shown in the insets. Note that the fluorescence in the pharynx of *phm-2(gk5114)* mutants and the rescue strains is derived from the inserted P*myo-2::GFP* transgene at the *phm-2* locus [53]. The weak fluorescence in the pharynx of *wild type* is due to the residual live OP50-GFP bacteria in the pharyngeal lumen. Scale bars = 250 µm. (**E**) Comparison of intestinal GFP fluorescence intensity among *wild type* (n = 25), *phm-2(gk5114)* (n = 37), and *phm-2(gk5114)* animals expressing *phm-2L* (n = 29) or *phm-2S* (n = 28). (**F**) Representative images showing body morphology of worms of the indicated genotypes. Scale bars = 100 µm. (**G**, **H**) Comparison of body volume (**G**) and body length (**H**) among *wild type* (n = 54), *phm-2(gk5114)* (n = 54), and *phm-2(gk5114)* animals expressing *phm-2L* (n = 49) or *phm-2S* (n = 56). Bar graphs represent mean ± SD. Asterisks (*) and pound signs (^#^) indicate statistically significant differences compared with *wild type*, and *phm-2(gk5114)*, respectively (*** *p* < 0.001, ^###^ *p* < 0.001, one-way *ANOVA* followed by Tukey’s post hoc test).

We next examined whether the two isoforms tested above could rescue the pharyngeal defect associated with *phm-2* mutations. Because defective pharyngeal function allows live bacteria to accumulate in the intestine, we fed the animals GFP-expressing *E. coli* (OP50-GFP) and quantified intestinal GFP fluorescence. As expected, *phm-2* mutants exhibited substantially increased intestinal GFP signals compared with *wild type* animals (**Figure 3D, E**). Expression of the long PHM-2 isoform reduced intestinal GFP fluorescence to approximately *wild type* levels, whereas expression of the short isoform had no detectable effect. These findings suggest that the long, but not the short, PHM-2 isoform is sufficient to support normal pharyngeal function.

Finally, we compared body morphology among the different genotypes. Consistent with previous observations [46], *phm-2* mutants exhibited a scrawny body morphology, characterized by reductions in both body volume and body length (**Figure 3F**–**H**). Expression of the long isoform restored both measurements to approximately *wild type* levels, whereas the short isoform failed to rescue the morphological defects. Together, these results indicate that the long PHM-2 isoform, but not the short isoform, is important for the reproductive, pharyngeal, and morphological functions examined in this study.

### Overexpression of the long PHM-2 isoform causes tissue-dependent deleterious phenotypes

The finding that PHM-2 promotes skipping of its own large alternative exon, together with the observation that the long isoform contributes to the physiological functions examined here, suggests that proper regulation of PHM-2 isoform production is important for normal physiology. To investigate the consequences of altering the balance of PHM-2 isoforms, we overexpressed the long isoform (*phm-2L*) specifically in the pharynx or nervous system using the *myo-2* and *rab-3* promoters, respectively, and examined body morphology, locomotion, and reproductive performance.

Overexpression of *phm-2L* in the pharynx resulted in a pronounced scrawny body morphology, with substantial reductions in both body volume and body length (**Figure 4A**–**C**). In contrast, neuronal overexpression had little effect on body volume and caused a more modest reduction in body length. We also examined locomotion behavior and found that neuronal overexpression of *phm-2L* significantly reduced locomotion speed, whereas pharyngeal overexpression did not cause an apparent locomotion defect (**Figure 4D**). These results indicate that elevated PHM-2L levels can produce distinct morphological and behavioral phenotypes depending on the tissue in which the protein is overexpressed.

**Figure 4.**
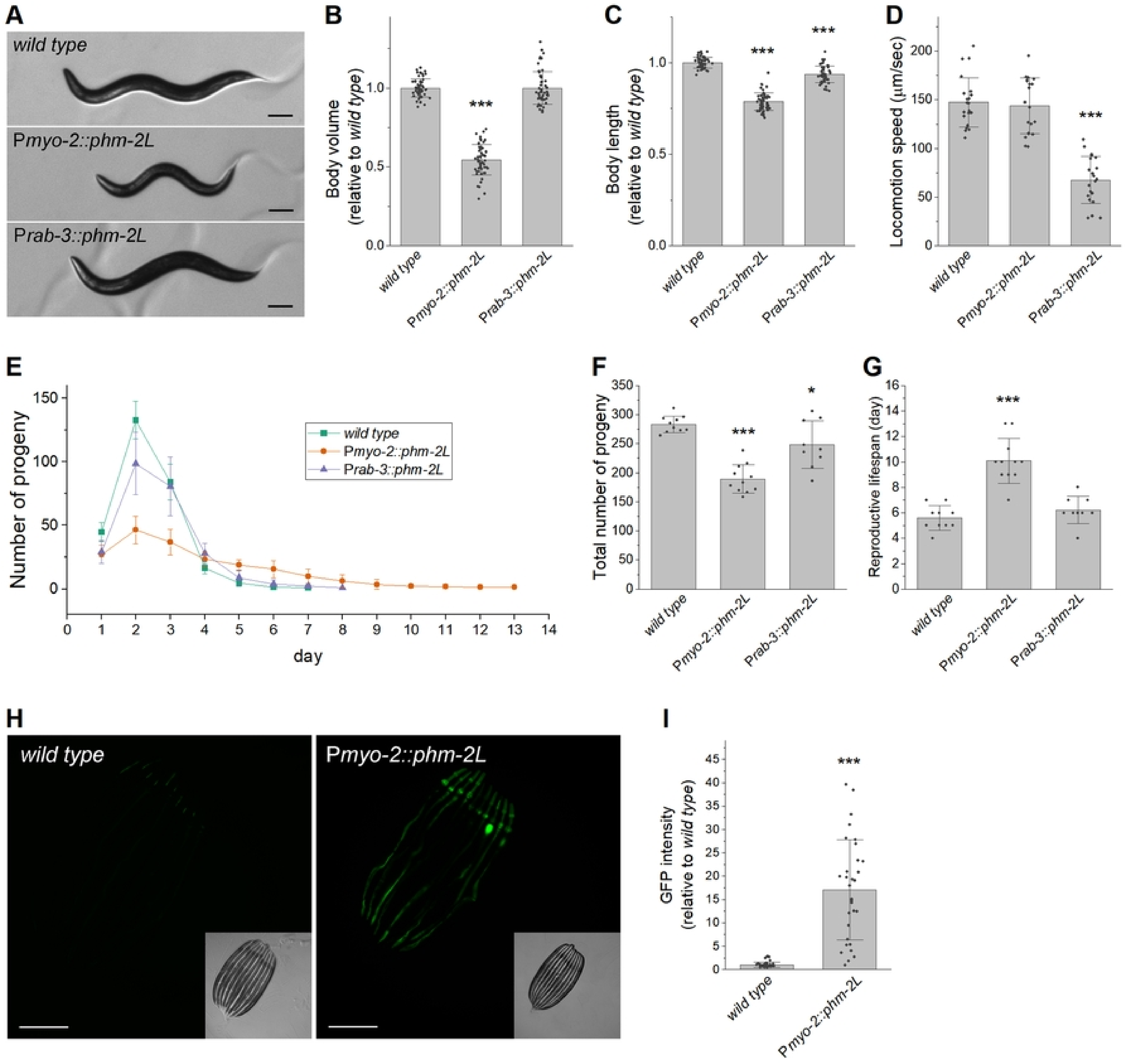
Tissue-specific overexpression of the long PHM-2 isoform causes distinct phenotypic effects. (**A**) Representative images showing body morphology of *wild type* and transgenic animals overexpressing the long PHM-2 isoform in the pharynx (P*myo-2::phm-2L*) or nervous system (P*rab-3::phm-2L*). Scale bars = 100 µm. (**B**, **C**) Comparison of body volume (**B**) and body length (**C**) among *wild type* (n = 56) and animals overexpressing *phm-2L* in the pharynx (n = 56) or nervous system (n = 57). (**D**) Comparison of locomotion speed among *wild type* (n = 22) and animals overexpressing *phm-2L* in the pharynx (n = 20) or nervous system (n = 21). (**E**) Daily progeny production of *wild type* (n = 10) and animals overexpressing *phm-2L* in the pharynx (n = 11) or nervous system (n = 9). (**F**, **G**) Comparison of total brood size (**F**) and reproductive lifespan (**G**) of animals shown in (**E**). (**H**) Representative fluorescence images showing intestinal accumulation of GFP-expressing *E. coli* (OP50-GFP) in *wild type* and animals overexpressing *phm-2L* in the pharynx. Corresponding DIC images are shown in the insets. Note that the fluorescence in the pharynx of *phm-2L* overexpression strain is derived from the transgenic marker (P*myo-2::YFP*). The weak fluorescence in the pharynx of *wild type* is due to the residual live OP50-GFP bacteria in the pharyngeal lumen. Scale bars = 250 µm. (**I**) Comparison of intestinal GFP fluorescence intensity between *wild type* (n = 37) and animals overexpressing *phm-2L* in the pharynx (n = 31). Bar graphs represent mean ± SD. Asterisks (*) indicate statistically significant differences compared with *wild type* (* *p* < 0.05, *** *p* < 0.001, one-way *ANOVA* followed by Tukey’s post hoc test for comparisons among three groups, and Welch’s two-sample *t*-test for comparisons between two groups).

We next examined the effects of *phm-2L* overexpression on reproductive performance. Pharyngeal overexpression significantly reduced total brood size and prolonged reproductive lifespan (**Figure 4E**–**G**). In contrast, neuronal overexpression caused a slight reduction in total brood size but did not substantially alter reproductive lifespan (**Figure 4E**–**G**). We also observed an egg-laying defect in the neuronal overexpression strain, as evidenced by an increased number of embryos retained within the uterus (**Supplemental Figure 3**). This finding suggests that elevated PHM-2L expression in neurons interferes with the neuronal control of egg laying.

Because pharyngeal overexpression of *phm-2L* caused morphological and reproductive defects resembling some of those observed in *phm-2* mutants, we further investigated whether elevated PHM-2L expression might impair pharyngeal function. We fed the animals OP50-GFP and examined intestinal GFP accumulation. Compared with *wild type* animals, worms overexpressing *phm-2L* in the pharynx exhibited substantially increased intestinal GFP fluorescence (**Figure 4H, I**), consistent with impaired pharyngeal function.

Together, these results indicate that elevated PHM-2L expression produces tissue-dependent deleterious effects. Pharyngeal overexpression compromises pharyngeal function and body morphology and prolongs reproductive lifespan, whereas neuronal overexpression impairs locomotion and egg laying. These findings suggest that maintaining appropriate PHM-2L expression levels is important for normal physiological function and provide further support for the biological significance of PHM-2 autoregulatory splicing.

## Discussion

In this work, we investigated the *in vivo* molecular functions of PHM-2, the *C. elegans* homolog of the mammalian SAFB family proteins, and identified it as an important regulator of gene expression and alternative splicing. Through transcriptomic and functional analyses, we revealed an autoregulatory mechanism through which PHM-2 promotes skipping of an alternative exon in its own transcript.

Moreover, our results suggest that maintaining a proper expression level of the long PHM-2 isoform is important for its function and overall organismal physiology.

Our differential gene expression analyses revealed that loss of PHM-2 leads to the upregulation of 2,806 genes and downregulation of 225 genes, suggesting that PHM-2 predominantly has a negative influence on gene expression, although the underlying mechanisms remain to be elucidated. Because *phm-2* mutants exhibit pharyngeal defects and other organismal and physiological abnormalities [46], some of the transcriptional changes observed in the mutants likely represent indirect (secondary) responses to these defects. In future studies, acute depletion of PHM-2 followed by RNA-seq may help identify primary transcriptional targets of PHM-2. Furthermore, because our analyses were performed using RNA extracted from whole animals, they do not reveal tissue-specific transcriptional responses. Given that *phm-2* mutant phenotypes involve multiple tissues, including the pharynx, nervous system, and reproductive system [45, 46], identifying tissue-specific targets of PHM-2 will also be an important direction for future studies.

Consistent with the established roles of SAFB proteins in alternative splicing, we identified 84 significant alternative splicing events affecting 72 genes in *phm-2* mutants. Through RIP-qPCR analysis, we further showed that PHM-2 protein associates with *phm-2* mRNA, suggesting that PHM-2 may regulate its own expression through an RNA-mediated mechanism. Whether PHM-2 directly binds its own pre-mRNA or associates with it indirectly through a larger RNA-processing complex remains to be determined. Previous studies have shown that mammalian SAFB proteins preferentially associate with purine- or adenosine-rich RNA sequences to influence RNA splicing [42, 43]. Interestingly, approximately 65% the nucleotides in the large alternative exon of *phm-2* are purines. These observations raise the possibility that PHM-2 and mammalian SAFB proteins may share similar RNA-recognition preferences. Future studies using crosslinking and immunoprecipitation followed by sequencing (CLIP-seq) are needed to define the RNA-binding specificity of PHM-2 and distinguish its direct splicing targets from indirect effects.

Our rescue assays show that the long isoform of PHM-2, but not the short isoform, could rescue *phm-2* mutant phenotypes, suggesting that the long isoform is likely required for PHM-2 physiological functions examined in this study. Nevertheless, the short isoform may have roles that were not assessed here. Interestingly, overexpression of the long PHM-2 isoform in either the pharynx or neurons produced deleterious effects, although the resulting phenotypes differed between the two tissues. These observations suggest that proper expression levels of PHM-2 are important for its physiological functions and that its effects are tissue-dependent. Excess PHM-2 may disrupt the expression or processing of specific target RNAs, thereby impairing tissue function. The distinct phenotypes caused by tissue-specific overexpression provide an opportunity to use forward genetic screens to identify tissue-specific factors and pathways that mediate PHM-2 function.

One major finding of this study is that PHM-2 regulates alternative splicing of its own transcript. Unlike many RBPs that regulate their own expression through alternative splicing coupled to nonsense-mediated mRNA decay (AS-NMD) [10–14, 54, 55], PHM-2 appears to control the production of functionally distinct protein isoforms by promoting skipping of a large alternative exon. To our knowledge, such an autoregulatory splicing mechanism has not been described for SAFB-related proteins. Similar mechanisms have been reported for other RBPs. For example, members of the Fox family regulate alternative splicing of their own transcripts by promoting skipping of an exon encoding part of the RNA recognition motif, generating stable protein isoforms with reduced RNA-binding activity that can function as dominant-negative regulators [21]. Similarly, the *Drosophila* SR proteins RBP1 and RBP1-like autoregulate alternative 3′ splice-site selection to control the relative production of protein isoforms with distinct C-terminal domains and opposing effects on splicing regulation [22]. More recently, an evolutionarily conserved autoregulatory mechanism was identified for the Muscleblind-like protein MBL-1, in which alternative splicing generates long and short isoforms with distinct subcellular localizations and biological functions [23]. These findings illustrate that autoregulatory alternative splicing can regulate not only the abundance but also the functional properties of RBPs through the production of distinct protein isoforms. Thus, this mechanism provides an important strategy for fine-tuning RBP activity and maintaining proper RNA-processing functions.

In summary, our study demonstrates that PHM-2 is an important regulator of gene expression and alternative splicing in *C. elegans* and identifies a previously unrecognized autoregulatory mechanism in which PHM-2 controls splicing of its own transcript. Our findings reveal a link between PHM-2 isoform regulation and organismal phenotypes and offer new insight into how a SAFB-related protein couples RNA processing to physiological function. This work also provides a foundation for future studies investigating the potential conservation of SAFB autoregulation in other systems.

## Materials and Methods

### C. elegans culture and strains

*C. elegans* strains were cultured on nematode growth medium (NGM) plates seeded with *Escherichia coli* OP50 at 20°C. The following strains were used in this study: *wild type*: N2 (Bristol). ZW996: *phm-2(zw67).* ZW1070: *phm-2(zw93).* VC4040: *phm-2(gk5114[loxP + myo-2p::GFP::unc-54 3’ UTR + rps-27p::neoR::unc-54 3’ UTR + loxP])*. BJC126: *bcIs010(Prab-3::phm-2L; Prab-3::GFP)*. BJC342: *bcIs013(Prab-3::phm-2L::GFP; Pmyo-2::mStrawberry)*. BJC345: *bcEx101(Pphm-2::phm-2L; Pmyo-2::mStrawberry); phm-2(gk5114[loxP + myo-2p::GFP::unc-54 3’ UTR + rps-27p::neoR::unc-54 3’ UTR + loxP])*. BJC346: *bcEx102(Pphm-2::phm-2S; Pmyo-2::mStrawberry); phm-2(gk5114[loxP + myo-2p::GFP::unc-54 3’ UTR + rps-27p::neoR::unc-54 3’ UTR + loxP])*. BJC349: *bcIs016 (Pphm-2::phm-2SN::GFP)*. BJC350: *bcIs016 (Pphm-2::phm-2SN::GFP); phm-2(zw67)*. BJC351: *bcIs016 (Pphm-2::phm-2SN::GFP); phm-2(zw93)*. BJC354: *bcEx106(Pmyo-2::phm-2L; Pmyo-2::GFP)*. BJC358: *bcIs110(Pphm-2::GFP)*. BJC359: *bcIs110(Pphm-2::GFP); phm-2(zw67)*. BJC360: *bcIs110(Pphm-2::GFP); phm-2(zw93)*.

### RNA isolation, library preparation and sequencing

Mixed-stage worms from 3–4 culture plates were collected by washing three times with pre-cooled M9 buffer at 4°C. Three biological replicates were collected for each strain. Total RNA was extracted using TRIzol reagent (Invitrogen, 15596026) according to the manufacturer’s instructions. Directional sequencing libraries were prepared using the VAHTS Universal V10 RNA-seq Library Prep Kit for Illumina (Vazyme, NR606-01). Briefly, mRNA was purified from total RNA using poly-T oligo-attached magnetic beads. Following fragmentation, first-strand cDNA was synthesized using random hexamer primers, followed by second-strand cDNA synthesis using dUTP in place of dTTP. Libraries were prepared through end repair, A-tailing, adapter ligation, size selection, USER enzyme digestion, amplification and purification. Library concentrations and size distributions were assessed using a Qubit fluorometer, quantitative real-time PCR, and a Bioanalyser. After quality control, libraries were pooled based on the effective concentration and the expected sequencing depth, and sequenced on an Illumina platform to generate 150-bp paired-end reads. Sequencing was performed by Novogene, Inc.

### Sequencing data processing

Raw sequencing reads were processed to remove adapter sequences and low-quality reads. Reads containing more than 10% ambiguous nucleotides (N) in either read or more than 50% low-quality bases (Phred quality score <5) were discarded. The resulting clean reads were aligned to the *Caenorhabditis elegans* reference genome (WBcel235) using HISAT2 (v2.2.1) [56]. Transcript assembly was performed using StringTie (v3.0.1), and gene-level read counts were obtained using featureCounts (v2.1.1) [57].

### Differential expression analysis

Differential gene expression analysis between two conditions was performed using the DESeq2 R package (v1.42.0) [58]. Briefly, gene-level read counts were used to estimate differential expression between conditions. The resulting *p*-values were adjusted for multiple testing using the Benjamini-Hochberg method to control the false discovery rate (FDR). Genes with an adjusted *p*-value (padj) < 0.05 and an absolute log2(fold change) > 1 were considered significantly differentially expressed.

### Gene Ontology and KEGG enrichment analysis

Gene Ontology (GO) and Kyoto Encyclopedia of Genes and Genomes (KEGG) pathway enrichment analyses of differentially expressed genes were performed using the clusterProfiler R package (v4.8.1) [59], in which gene length bias was corrected. GO enrichment analysis was conducted for the biological process. GO terms and KEGG pathways with adjusted *p*-values (padj) < 0.05 were considered significantly enriched.

### Alternative splicing analysis

Alternative splicing (AS) events were identified and quantified using rMATS (v4.3.0) [60]. The analysis included five major classes of alternative splicing events: skipped exon (SE), alternative 5′ splice site (A5SS), alternative 3′ splice site (A3SS), mutually exclusive exon (MXE), and retained intron (RI). AS events with a false discovery rate (FDR) < 0.05 and absolute IncLevelDifference > 0.1 were considered statistically significant. Sashimi plots were generated using rmats2sashimiplot (v4.0.0) (https://github.com/Xinglab/rmats2sashimiplot/).

### Reverse transcription and quantitative PCR (RT-qPCR)

Total RNA was extracted from mixed-stage worms using TRIzol Reagent (Invitrogen, 15596026). For each sample, 2 μg total RNA was reverse transcribed using the Maxima First Strand cDNA Synthesis Kit (Thermo Scientific, K1672) according to the manufacturer’s instructions. qPCR was performed in a 10-μl reaction volume using PowerUp SYBR Green Master Mix (Thermo Scientific, A25777) on a CFX Opus 96 Real-Time PCR System (Bio-Rad). The amplification conditions were as follows: initial polymerase activation at 95°C for 3 min, followed by 40 cycles of denaturation at 95°C for 10 s, annealing at 62°C for 10 s, and extension at 72°C for 20 s. Relative mRNA levels were calculated using the comparative Ct (2⁻^ΔΔCt^) method and expressed as fold changes relative to the control. qPCR was performed in technical triplicates, and each biological sample was independently normalized to the endogenous reference gene *act-1*. The primers used were as follows: *phm-2L*, 5′-GCCTGTTGAGCCAGAAGTCG (forward) and 5′-GGCTCCTCGACAAGAACAACC (reverse); *phm-2S,* 5′-GGAAATGATGAGAATGCAACTCG (forward) and 5′-TTGACGTCTCCATTCGCGT (reverse); *act-1,* 5′-GCCCAATCCAAGAGAGGTATCC (forward) and 5′-TGAGGAGGACTGGGTGCTCT (reverse).

### RNA immunoprecipitation (RIP)

RNA immunoprecipitation (RIP) assays were performed using the integrated strain expressing the PHM-2L::GFP fusion protein and the Magna RIP RNA-Binding Protein Immunoprecipitation Kit (MilliporeSigma, 17-700), according to the manufacturer’s instructions. Briefly, mixed-stage worms were homogenized and lysed in RIP lysis buffer. Equal amounts of lysate were incubated with either a mouse monoclonal anti-GFP antibody (clone N86/38, Thermo Scientific, 75-132) or the control IgG (provided with the kit), both pre-bound to protein A/G magnetic beads. After unbound materials were removed by washing, the beads were treated with proteinase K to digest the bound proteins, and RNA was subsequently extracted. RT-qPCR was performed using the primers for *phm-2L* and *act-1* (internal control), as described above.

### Generation of transgenic strains

The GFP reporter constructs P*phm-2::phm-2SN::GFP* (cp248, 20 ng/μl) and P*phm-2::GFP* (cp221, 20 ng/μl) were separately injected into *wild type* worms and integrated into the genome by UV irradiation. The resulting integrated strains were backcrossed to *wild type* worms three times and then crossed into the *phm-2(zw67)* and *phm-2(zw93)* mutant backgrounds to generate the corresponding mutant reporter strains.

The strain for the RNA immunoprecipitation (RIP) experiment was generated by injecting the P*phm-2::phm-2L::GFP* construct (cp250, 30 ng/μl) into *wild type* worms together with the transgenic marker P*myo-2::mStrawberry* (cp146, 10 ng/μl). The resulting transgene was integrated into the genome by UV irradiation, and the integrated strain was backcrossed to *wild type* worms three times.

For rescue experiments, *phm-2(gk5114)* mutants were injected with either the P*phm-2::phm-2L* (cp249, 10 ng/μl) or P*phm-2::phm-2S* (cp251, 10 ng/μl) construct, together with the transgenic marker P*myo-2::mStrawberry* (cp146, 10 ng/μl).

For pharyngeal overexpression experiments, *wild type* worms were injected with P*myo-2::phm-2L* (cp214, 60 ng/μl) together with P*myo-2::YFP* (cp004, 10 ng/μl) as a transgenic marker. For neuronal overexpression experiments, *wild type* worms were injected with P*rab-3::phm-2L* (cp074, 60 ng/μl) together with P*rab-3::GFP* (cp001, 10 ng/μl) as a transgenic marker.

### Fluorescence microscopy and quantification

Transgenic day 1 adult worms expressing the GFP reporter for alternative splicing (AS) were mounted on 2% agarose pads in M9 buffer containing 10 mM sodium azide, and images were acquired using a Leica THUNDER Imager 3D Tissue fluorescence microscope equipped with a Leica K8 digital camera. Corresponding differential interference contrast (DIC) images were also acquired for anatomical reference. Image acquisition settings were kept constant across strains.

For intestinal live bacterial accumulation assays, L4-stage worms were transferred onto NGM plates seeded with GFP-expressing *E. coli* (OP50-GFP) and imaged the following day using the same microscope. Before mounting, worms were transferred to NGM plates seeded with non-fluorescent *E. coli* OP50 and allowed to crawl for 20-30 s to remove residual OP50-GFP bacteria from their surfaces.

Fluorescence intensity was quantified using Leica LAS X software. For each worm, the region of interest (ROI) encompassing the pharynx (AS reporter) or intestine (live bacterial accumulation assay) was selected based on the corresponding DIC image, and the mean fluorescence intensity within the ROI was measured. Background fluorescence was measured from an adjacent region without GFP fluorescence and subtracted from the mean fluorescence intensity of the ROI. The resulting background-corrected mean fluorescence intensity was used for subsequent comparisons among strains.

### Analysis of reproductive phenotypes

To assess reproductive capacity over time, individual L4-stage hermaphrodites were placed on fresh NGM plates (designated day 1) and transferred to fresh plates daily until the cessation of egg-laying. Worms were maintained at 20°C, and the number of progeny produced on each day was counted two days after each transfer. The total number of progeny (brood size) was calculated as the sum of all progeny produced by an individual worm throughout its reproductive period. Reproductive lifespan was defined as the number of days from the L4 larval stage until the production of the last progeny. Animals were considered to have ceased reproduction when no new progeny were observed for two consecutive days. The reproductive lifespan (in days) was recorded for individual animals of each genotype. Animals that died before reproduction ceased were excluded from the analysis.

### Measurement of worm body volume and length

Day 2 adult worms were transferred to fresh NGM plates without food, and images were acquired using an Olympus SZX16 stereomicroscope equipped with an Allied Vision Alvium 1800 digital camera. Images were first processed using Adobe Photoshop (CS5, version 12.0.3), and worm body volume and length were then automatically measured using the WormSizer plugin (version 1.2.5) for Fiji/ImageJ (version 1.54t), as described by Moore et al. (2013) [61].

### Analysis of locomotion speed

Locomotion speed was analyzed using an automated worm-tracking and analysis system [62]. Briefly, a single young adult hermaphrodite was placed on an NGM plate without food and allowed to recover for approximately 30 s after transfer. Images of the worm were then acquired at 15 frames per second (fps) for 30 s using a digital camera (DMK37BUX273, The Imaging Source) mounted on a stereomicroscope (SMZ800, Nikon). The worm was continuously maintained in the center of the field of view using a motorized microscope stage (OptiScan ES111, Prior Scientific). Both the camera and the motorized stage were controlled by a custom-written program in MATLAB (The MathWorks). Images were analyzed using custom worm-tracking software written in MATLAB to quantify locomotion speed [62].

### Uterine embryo count

Day 2 adult worms were mounted on 2% agarose pads containing 10 mM sodium azide, and DIC images were acquired using the microscope described above. The total number of embryos retained in the uterus was manually counted from the DIC images.

### Statistical analysis

Statistical analyses and data plotting were performed using OriginPro 2021b (Originlab Corporation, Northampton, MA, USA). Comparisons between two groups were performed using either a paired sample *t*-test or Welch’s two-sample *t*-test, as appropriate. Comparisons among three or more groups were performed using one-way ANOVA followed by Tukey’s post hoc test. For RT-qPCR data, statistical analyses were performed using ΔCt values. Data are presented as mean ± standard deviation (SD). Statistical significance was defined as * *p* < 0.05, ** *p* < 0.01, *** *p* < 0.001, and ^###^ *p* < 0.001. Sample sizes (n) are reported in the corresponding figure legends.

### Data availability

The RNA-seq data generated in this study have been deposited in the Gene Expression Omnibus (GEO) under accession number GSE361466. All other data are available in the main text or supplementary materials. Strains and plasmids are available upon request.

## Acknowledgements

This work was supported by National Institute of Health (R35GM139620 to B.C). Some strains were provided by the CGC, which is funded by NIH Office of Research Infrastructure Programs (P40 OD010440).

## Supporting Information

**Supplemental Figure 1.** KEGG pathway enrichment analysis of differentially expressed genes in *phm-2(zw93)* mutants. (**A**) Dot plot showing enriched KEGG pathways among upregulated genes. No pathways were significantly enriched (padj < 0.05). (**B**) Dot plot showing enriched KEGG pathways among downregulated genes. Thirteen pathways were significantly enriched (padj < 0.05). Dot size represents gene count, and color indicates the adjusted *p*-value (padj). Full pathway lists are provided in **Supplemental Table 1**.

**Supplemental Figure 2.** PHM-2 does not appear to affect on its own promoter activity. Shown are fluorescence images of adult worms expressing P*phm-2::GFP* in the indicated genotypes. Corresponding DIC images are shown in the insets. Scale bars = 250 µm.

**Supplemental Figure 3.** Overexpression of *phm-2L* in neurons causes egg-laying defects. **(A)** Represntative DIC images of day 2 adult *wild type* worms and worms overexpressing *phm-2L* in neurons. Scale bars = 100 µm. (**B**) Comparison of the number of embryos retained in the uterus between *wild type* (n = 41) and worms overexpressing *phm-2L* in neurons (n = 47). Asterisks (*) indicate a statistically significant differences compared with *wild type* (\*\*\**p* < 0.001, Welch’s two-sample *t*-test).

**Supplemental Table 1**. Lists of genes identified by differential gene expression analysis, and GO and KEGG pathway enrichment analyses in *phm-2(zw93)* mutants.

**Supplemental Table 2**. List of alternative splicing events and genes showing significant changes in *phm-2(zw93)* mutants.

**Master Data Table**. Excel file with graph values for Figures 2–4 and Supplemental Figure 3.

